# Carbon-source specialization does not confer physiological independence in microbial communities

**DOI:** 10.64898/2026.12.10.773032

**Authors:** Sunil Tiwari, Somok Banerjee, Le Pham, Glen D’Souza

## Abstract

Metabolic specialization is a fundamental mechanism of niche differentiation, allowing microorganisms to partition resources and potentially enhance community performance. Yet the ecological consequences of specialization cannot be inferred from resource use alone. Here, we examined how carbon-source specialization influences individual physiology, community performance, and spatial population organization using complementary *Escherichia coli* specialists that partition ribose and xylose. Neither specialist exhibited a detectable growth rate advantage over its generalist parent, and the specialist community underperformed the generalist despite retaining the same collective resource-utilization capabilities. Community performance also fell below the additive expectation based on specialists grown independently on their respective substrates. Using microfluidics and automated time-lapse microscopy to resolve individual growth within communities, we uncovered pronounced physiological and compositional asymmetries between the specialists. Increasing the supply of the disadvantaged specialist’s substrate partially improved its representation, but differences in single-cell growth rates alone did not adequately predict changes in population composition under confinement. Further investigation revealed that xylose strongly delayed growth of the ribose specialist despite not supporting its growth. These findings demonstrate that metabolic complementarity does not necessarily confer physiological independence. More broadly, our results highlight how physiological responses to shared resource environments and spatial population processes can constrain the ecological benefits of resource partitioning.

**Significance Statement:** Microbial communities often contain organisms that specialize on different resources, a form of niche differentiation that can reduce competition and enhance community function. Yet we find that complementary carbon-source specialists can perform worse than a generalist capable of utilizing the same resources. An important constraint arises because organisms can remain physiologically responsive to resources they cannot utilize for growth. These previously hidden interactions generate physiological asymmetries, while spatial population dynamics further shape how individual growth translates into population representation. Our findings reveal that partitioning resources does not necessarily eliminate physiological interactions and highlight why understanding the ecological consequences of specialization requires considering not only which resources organisms consume, but also how they respond to their shared environment.

## Introduction

Metabolic specialization is a common route to niche differentiation in microbial communities. Even closely related microorganisms can differ in the resources they consume or the metabolic functions they perform, allowing populations to partition resources that would otherwise be shared (1, 2). Such differentiation can reduce competition and promote coexistence, particularly when differences in resource use offset differences in competitive ability (3, 4). Beyond its consequences for diversity, niche differentiation is typically considered an important mechanism linking biodiversity to ecosystem functioning (5, 6). However, whether metabolic complementarity translates into improved community performance depends on how individual organisms perform in the environment they share.

The consequences of metabolic specialization depend, in part, on how it alters individual physiology. Loss of metabolic functions can reduce cellular investment in unnecessary processes and potentially redirect resources toward retained functions (7). Such benefits underpin evolutionary explanations for the emergence of metabolic dependencies and division of labor in microbial communities (8, 9). However, specialization does not necessarily confer an individual growth advantage or improve collective performance. Although productivity increased more strongly with diversity in experimentally evolved specialist communities, generalist communities were, on average, more productive (10). Similarly, engineered microbial consortia illustrate that the benefits of carbon-source specialization depend on the organisms involved and the resources supplied (11, 12). These observations suggest that the consequences of specialization for individual growth, community function, and population representation cannot necessarily be inferred from one another.

An additional consideration is that metabolic specialization may restrict the resources an organism can utilize without restricting the range of resources to which its physiology responds. Ecological niches encompass both organisms’ responses to their environment and their effects on it (13). In microorganisms, however, metabolic niches are frequently characterized by the presence of catabolic pathways or the ability to grow on individual substrates. The loss of a catabolic enzyme may prevent growth on a substrate while leaving its transport, sensing, or associated regulatory responses intact. Adverse effects of additional sugars have been documented in engineered bacterial specialists (14), consistent with the regulatory organization of bacterial carbon metabolism. Consequently, a resource that supports the growth of one population may alter the physiology of another, even when the two populations do not compete for its utilization. Metabolic niche differentiation may therefore occur without physiological independence.

Understanding how these physiological responses influence community performance requires resolving the behavior of individual organisms within communities. Bulk measurements can obscure substantial physiological heterogeneity, even within genetically identical populations (15). Moreover, the ecological consequences of physiological differences depend on the physical environment in which organisms grow. Microorganisms frequently inhabit spatially structured environments, including biofilms, marine particles, soil aggregates, and host-associated surfaces, where growth and interactions occur within local neighborhoods(16–18). Under these conditions, population success depends not only on individual growth but also on cells’ ability to establish, expand, and retain space. Spatial organization can consequently influence population composition through processes that are not captured by measurements of growth alone (19–21).

Here, we investigated how metabolic specialization influences individual physiology, collective performance, and spatial population organization using a defined pair of *Escherichia coli* specialists that partition ribose and xylose. We first examined whether specialization confers an individual growth advantage and whether complementary specialists can reproduce the performance of their generalist parent across different resource environments. We then used time-lapse microfluidic microscopy to resolve individual growth within specialist communities and examine how physiological differences relate to population representation under spatial confinement. Finally, we investigated whether the growth of a specialist could be influenced by a resource that it cannot utilize. We find that metabolic complementarity does not confer physiological independence and that the ecological consequences of specialization depend on physiological responses to the shared resource environment and the spatial context of population growth.

## Results and Discussion

### Metabolic specialization shows no detectable growth-rate advantage

To examine the physiological consequences of metabolic specialization, we used two isogenic *E. coli* strains carrying complementary deletions in pentose-utilization pathways. Deletion of *rbsK*, encoding ribokinase, prevented growth on D-ribose as a sole carbon source, generating a xylose specialist, whereas deletion of *xylA*, encoding xylose isomerase, prevented growth on D-xylose as a sole carbon source, generating a ribose specialist under the conditions tested (Fig. 1A). We therefore refer to Δ*rbsK* as the xylose specialist and Δ*xylA* as the ribose specialist. These designations apply specifically to ribose and xylose, as both strains retained the ability to grow on glucose. The specialists were differentially fluorescently labeled to distinguish their contributions in mixed communities. Their wild-type parent, capable of utilizing both sugars, served as the generalist reference.

**Figure 1.**
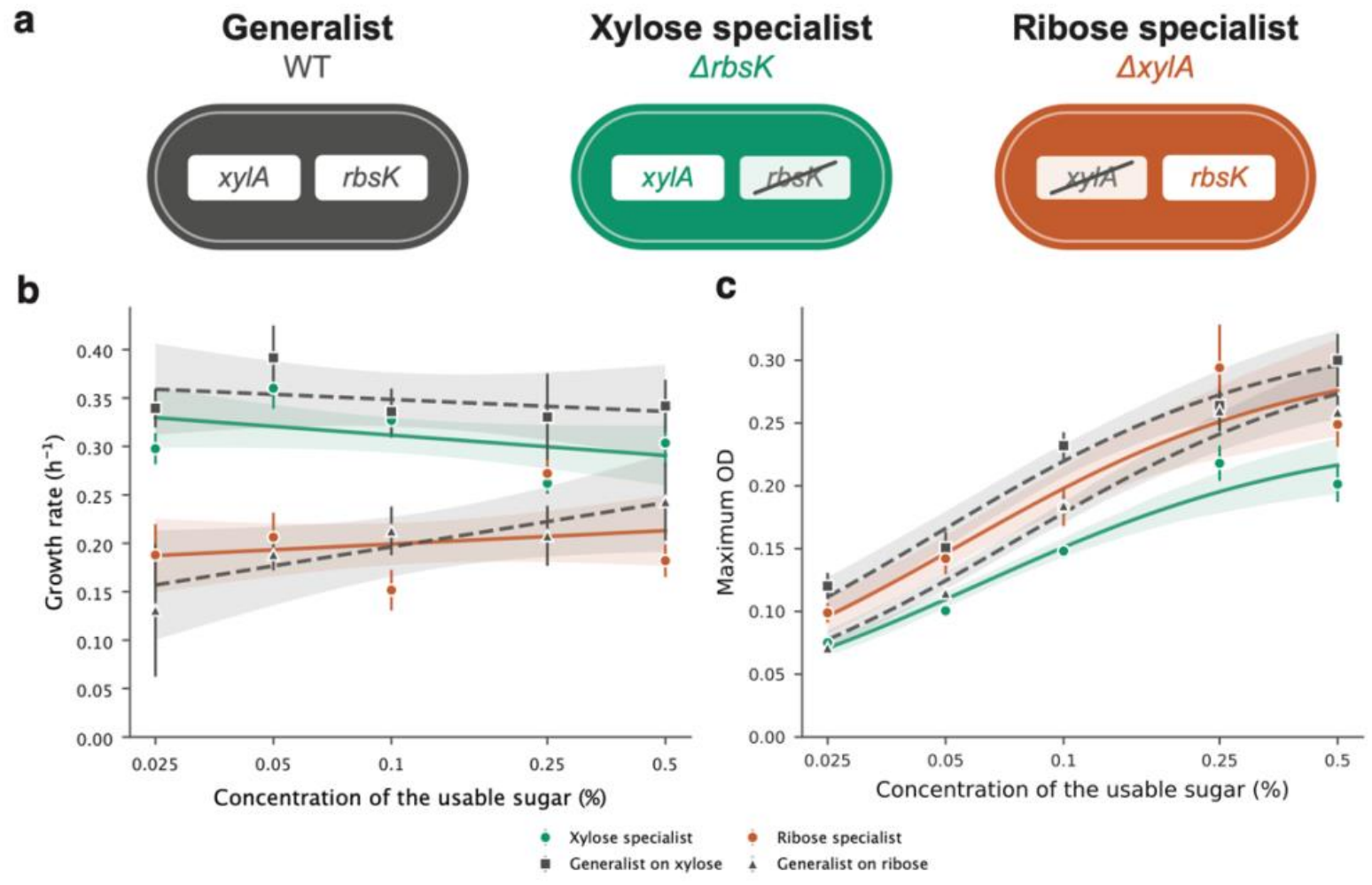
Physiological consequences of carbon-source specialization. (A) Schematic of the complementary *E. coli* specialist and the generalist strains. (B) Maximum growth rates of the xylose specialist (green), ribose specialist (orange), and generalist (gray) across the concentration range of each strain’s usable sugar (0.025–0.5% w/v). Specialist strain responses were measured in two independent plate reader runs, with approximately 13–14 growing wells per concentration; the generalist strain was measured across the same concentration series (nine wells per concentration). Regression slopes for the specialists were −0.009 h^-1^ per doubling of xylose (95% CI, −0.021 to +0.003; P = 0.13) and +0.006 h^-1^ per doubling of ribose (95% CI, −0.008 to +0.020; P = 0.40). Across the measured range, specialist–generalist growth-rate differences were −0.037 h^-1^ on xylose (95% CI, −0.069 to −0.006; P = 0.019) and −0.001 h^-1^ on ribose (95% CI, −0.037 to +0.035; P = 0.95), with no detectable genotype-by-concentration interactions (P = 0.71 and 0.26). (C) Maximum OD across the same substrate concentration series. The xylose specialist showed a maximum-OD deficit of 0.065 units relative to the generalist (95% CI, 0.049 to 0.081; P = 1 × 10^-12^), whereas the ribose specialist showed no detectable difference (+0.014; 95% CI, −0.011 to +0.040; P = 0.27). Saturating fits gave maximum OD values of 0.243 and 0.324 for the xylose specialist and its generalist reference, and 0.306 and 0.315 for the corresponding ribose comparison. Points represent condition means ± standard error of the mean (SEM); fitted lines show regression or saturating model estimates with 95% confidence bands.

We first asked whether specialization improved growth on the substrate retained by each strain. Across a 0.025–0.5% (w/v) concentration range of their respective usable sugars, neither specialist exhibited a consistent increase in growth rate with resource supply (Fig. 1B). The generalist showed similarly limited changes in growth rate over the same concentration range. Direct comparisons between specialists and the generalist revealed no detectable growth-rate advantage associated with either deletion. Thus, eliminating a catabolic function did not confer a growth-rate advantage under the conditions examined.

We next examined whether specialization influenced the maximum optical density (OD_600_), which was used as a proxy for biomass accumulation. In contrast to growth rate, maximum OD increased strongly with substrate concentration for both specialists and the generalist (Fig. 1C). However, the consequences of specialization differed between the two substrates. On xylose, the specialist consistently reached a lower maximum OD than the generalist across the resource gradient. On ribose, the specialist and generalist showed no detectable difference in maximum OD. Thus, specialization produced a substrate-dependent difference in biomass accumulation without a detectable advantage in growth rate.

To determine whether these differences reflected broad physiological consequences of the deletions, we additionally examined growth on glucose, which both specialists could metabolize. On glucose, both specialists exhibited growth rates and maximum OD values comparable to those of the generalist (Fig. S1). Thus, the pentose-associated differences were not accompanied by a detectable general growth defect on the control substrate.

Together, these results show that the physiological consequences of specialization are neither uniformly beneficial nor necessarily equivalent across metabolic functions. Although both specialists have reduced metabolic capabilities, neither gained a detectable advantage in maximum growth rate, and one experienced reduced biomass accumulation. We therefore examined whether the benefits of specialization might instead emerge at the community level.

### Complementary carbon specialists underperform the generalist

We next asked whether the combined performance of complementary specialists could reproduce or exceed that of a generalist capable of utilizing both substrates. To address this, we grew the specialist community and the generalist across an equal-ratio ribose–xylose series spanning 0.05–1.0% concentration range of the total sugar. This series varied total sugar concentration while retaining a 1:1 ribose-to-xylose ratio.

The specialist community consistently exhibited lower growth rates and maximum OD than the generalist across the resource gradient (Fig. 2A, B). Moreover, the difference in maximum OD became more pronounced as resource availability increased. Although additional resources supported greater biomass accumulation in both communities, the generalist responded more strongly than the specialist pair. Collectively retaining the ability to grow on both sugars was therefore insufficient for the coculture to reproduce generalist performance under these batch conditions.

**Figure 2.**
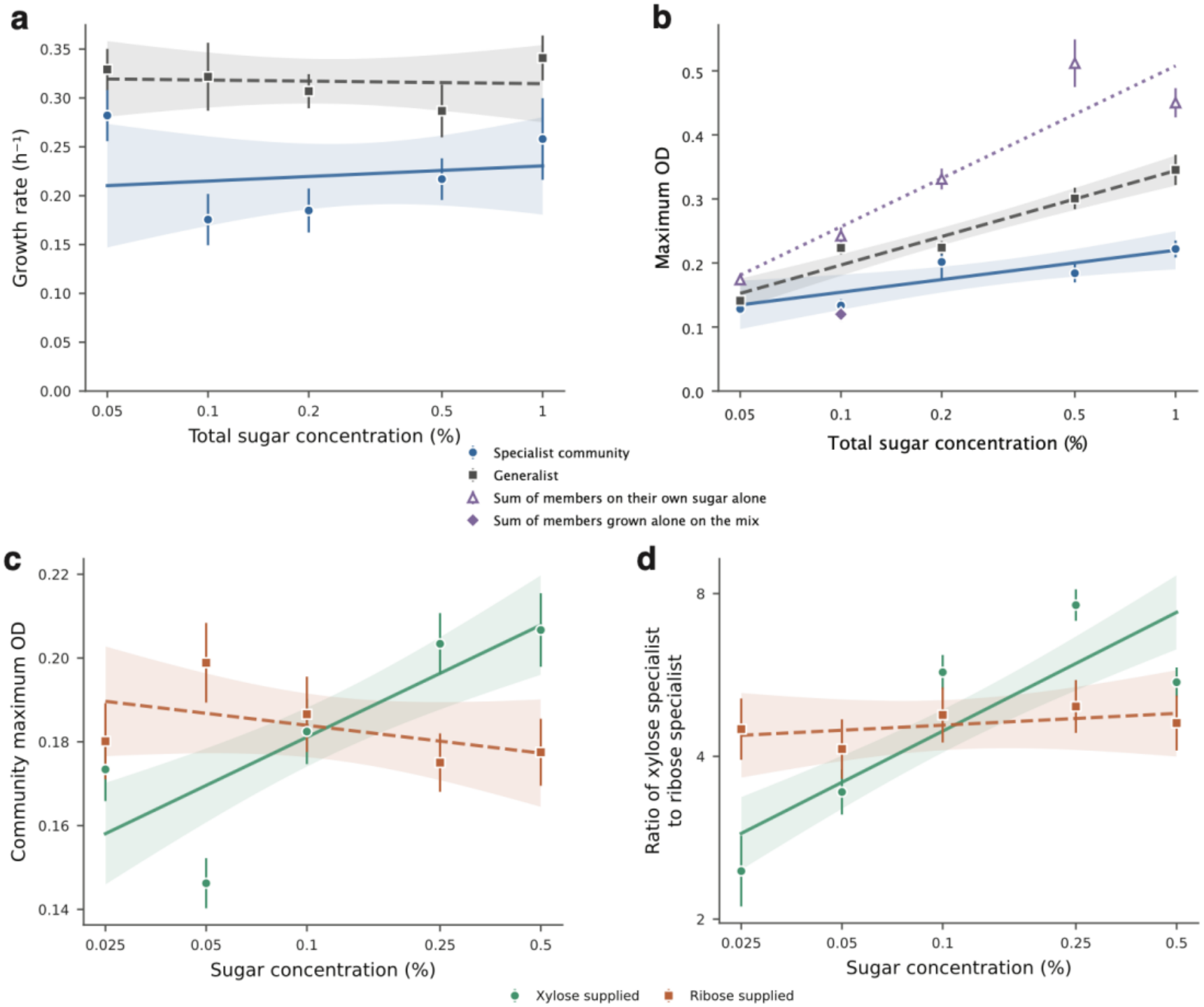
Complementary carbon specialists underperform the generalist. **(A)** Maximum growth rates of the specialist community (blue) and generalist (gray) across an equal-ratio ribose–xylose concentration series spanning 0.05–1.0% total sugar. The generalist grew faster across the range by 0.095 h^-1^ (95% CI, 0.057 to 0.133; P = 5 × 10^-6^), and there was no genotype-by-concentration interaction (P = 0.65). (B) Maximum OD across the same concentration series. At the center of the measured range (0.24% total sugar) the generalist exceeded the community by 0.074 OD units (95% CI, 0.051 to 0.097; P = 2 × 10^-8^), and the gap widened with supply: generalist maximum OD increased by approximately 0.044 units per doubling of total sugar, compared with 0.020 units for the specialist community (difference in slopes, P = 0.0019). Open triangles indicate the additive expectation calculated from the sum of the specialists’ maximum OD values when grown separately on their usable sugars at matched concentrations; the community reached 0.74, 0.55, 0.61, 0.36, and 0.49 of this expectation across increasing total-sugar concentrations (all P ≤ 0.008). The filled diamond is the alternative additive benchmark: the sum of the two specialists each grown alone on the mixed medium, measured at 0.1% total sugar only. It was 0.120 OD (95% CI, 0.109 to 0.131), compared with 0.126 OD for the coculture under those conditions (6 of 9 wells grew; P = 0.47). (C) Community maximum OD across the independently varied ribose and xylose concentration matrix. Maximum OD increased by 0.0114 units per doubling of xylose (95% CI, 0.0069 to 0.0160; P = 2 × 10^-6^; n = 144 growing wells), whereas the ribose response was −0.0022 units per doubling (P = 0.33). (D) Within-channel fluorescence ratio of the xylose and ribose specialists across the resource matrix. The log_2_ fluorescence ratio increased by 0.314 per doubling of xylose (95% CI, 0.243 to 0.385; P = 5 × 10^-15^; n = 150 wells), with no detectable ribose effect (P = 0.39). Fluorescence signals were not calibrated to absolute population fractions. Panels A and B use total sugar concentration; panels C and D use the concentration of each independently varied sugar.

We then asked whether the specialist community performed as expected from the independent contributions of its members. To establish an additive benchmark, we summed the maximum OD values of the specialists grown separately on their respective usable substrates at concentrations matching those supplied in the mixture. The coculture consistently fell below this expectation (Fig. 2B). Therefore, the specialist community did not achieve the combined performance that its members exhibited when supplied independently with their usable resources.

However, this comparison assumes that a specialist’s physiological performance remains unchanged in the presence of a second sugar that does not support its growth on its own. To examine this assumption, we considered a separate additive benchmark in which each specialist was grown alone in the same mixed-sugar environment experienced by the community (Fig. 2B). In this comparison, the summed monoculture maximum OD was not detectably different from that of the coculture at the single matched condition containing 0.05% ribose and 0.05% xylose. The distinction between these benchmarks is important. Relative to their performance on individual substrates, the specialists exhibited substantial sub-additivity when combined in mixed-resource conditions. Yet no additional deficit was detected when the benchmark incorporated growth of the individual specialists in the same mixed-resource environment. This result is consistent with a contribution from individual physiological responses to the complete resource environment. However, these experiments could not resolve the contribution of interactions between populations in the observed sub-additivity.

### Resource partitioning produces asymmetric community responses

If complementary specialists functioned independently on their respective substrates, increasing either resource might be expected to improve the contribution of the population capable of utilizing it. We therefore independently varied ribose and xylose concentrations in a 5 × 5 resource matrix to examine how each resource influenced community performance and the relative contributions of the specialists. Increasing one sugar at a fixed supply of the other changes both total sugar concentration and the resource ratio, so these contrasts do not isolate a ratio effect independently of total supply.

The community’s maximum OD increased with supplied xylose concentration, whereas no linear trend with ribose concentration was detected (Fig. 2C). The relative fluorescence signals of the specialists exhibited a similar asymmetry. Increasing xylose shifted the fluorescence ratio toward the xylose specialist, while increasing ribose produced no detectable directional change (Fig. 2D). These results demonstrate that the two substrates did not contribute equivalently to community performance, despite being partitioned between complementary specialists. The community’s collective response to resource enrichment could not be predicted simply by assigning each resource to the organism capable of metabolizing it.

Nevertheless, fluorescence signal ratios do not directly measure individual growth or provide calibrated population fractions. Differences in fluorescence may reflect changes in population representation as well as in the physiological state of the labeled organisms, including fluorescent protein expression and maturation (22). Resolving the growth of each specialist while the two populations grew together was therefore necessary to determine how the individual populations responded to their shared resource environment.

### Single-cell measurements reveal unequal growth and spatial representation

We therefore resorted to time-lapse microscopy of communities growing in microfluidic growth chambers to measure individual cell growth alongside the relative representation and spatial organization of the specialist strains (Fig. 3A–C). This approach also enabled us to examine the ecological consequences of physiological differences in spatially structured systems, a feature of many natural microbial habitats, while continuously replenishing the supplied resources.

**Figure 3.**
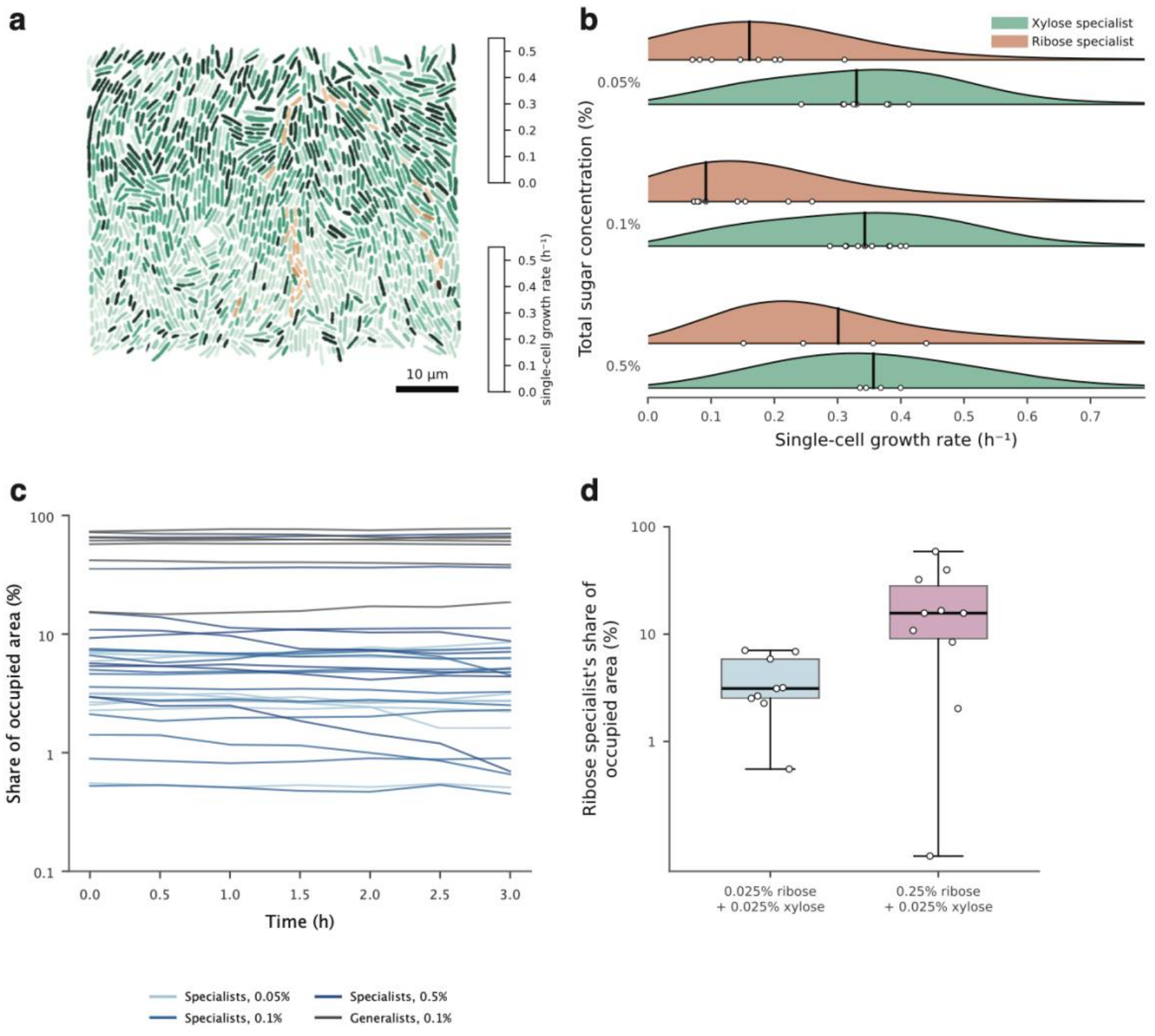
Individual growth and spatial representation of carbon specialists in microfluidic growth chambers. Data were obtained from four microfluidic imaging runs comprising 45 chambers, including 38 specialist chambers and seven differentially labeled generalist-control chambers. The final curated tracking dataset contains 111,396 cell tracks. (A) Representative specialist chamber at 0.1% total sugar, with cells colored by genotype and shaded according to their measured individual growth rate. Scale bar, 10 µm. (B) Single-cell growth-rate distributions of the specialists across total-sugar concentrations, with per-chamber medians shown as points. The xylose specialist grew faster in 27 of 29 evaluable specialist chambers, with an overall paired growth-rate ratio of 2.06 (P = 4 × 10^-8^). Generalist strains differed by 1.07-fold (P = 0.30), and the specialist–generalist contrast in growth-rate asymmetry was significant (P = 8.2 × 10^-4^). Across equal-resource conditions, xylose-specialist growth changed by +0.006 h^-1^ per doubling of total sugar (P = 0.47), whereas ribose-specialist growth changed by +0.042 h^-1^ per doubling (P = 0.021). (C) Share of occupied area over a matched 3.25-h observation window. Each line depicts a chamber: the ribose specialist in equal-supply specialist chambers (blue) and the corresponding neutrally labeled generalist strain chambers (gray). Across all 38 specialist chambers (including the ten-fold-ribose chambers in D), the ribose specialist’s median standing share was 5.77%, compared with 61.4% for the corresponding generalist label (P = 2 × 10^-5^). Over the observation window, the ribose specialist’s logit share declined by approximately 0.15 across these chambers (P = 0.044), while the generalist-control change was +0.002 (P = 0.94). (D) Ribose-specialist standing representation at matched xylose supply of 0.025%, with 0.025% or 0.25% ribose. Median occupied-area fractions were 3.11% and 15.68%, respectively (P = 0.025; n = 9 and 10 chambers). Box plots show medians, quartiles, and full ranges, with individual chambers overlaid. Chambers are the experimental units for the reported comparisons.

The specialist communities exhibited pronounced inequality in population representation across the three equal-resource conditions tested (Fig. 3A, C): 0.025% ribose plus 0.025% xylose, 0.05% ribose plus 0.05% xylose, and 0.25% ribose plus 0.25% xylose. The xylose specialist dominated the cell counts, while the ribose specialist constituted only a small fraction of the communities (Fig. 3C). This compositional imbalance was more pronounced than that observed in the differentially labeled generalist controls.

The compositional asymmetry was accompanied by a consistent difference in individual growth. Across the specialist chambers, the xylose specialist generally grew faster than the ribose specialist, whereas the differently labeled generalist cells showed no comparable directional asymmetry (Fig. 3B and Fig. S3A). Direct comparison with the generalist cells also revealed reduced cellular growth performance within the specialist community (Fig. S3B). The strain-resolved measurements establish that the two specialists experienced different cellular growth performance within shared chambers.

Resource availability influenced these differences. Across the equal-resource concentration series, the xylose specialist’s growth rate showed no detectable concentration trend, whereas the ribose specialist exhibited a stronger response, particularly at the highest resource concentration (Fig. 3B). The ribose specialist’s standing representation also increased with resource availability (Fig. S3D). These observations indicate that the physiological and compositional asymmetries varied with the shared resource environment.

Much of the population imbalance, however, was already present at the start of the analyzed observation window. The ribose specialist’s relative representation declined modestly during imaging, but this change was small compared with the pronounced difference in standing composition (Fig. 3C). Spatial assortment also remained approximately stable during the observation period, despite differing between specialist and neutral generalist communities (Fig. S3E).

We further examined whether increasing the availability of the disadvantaged specialist’s own substrate could improve its representation. At a fixed supplied xylose concentration of 0.025%, chambers receiving 0.25% ribose had a higher standing ribose-specialist occupied-area fraction than chambers receiving 0.025% ribose (Fig. 3D). The median single-cell growth rates of the ribose specialist were also higher under ribose enrichment, although this difference was not statistically resolved (Fig. S3F). Nevertheless, the ribose specialist remained a minority. Thus, higher ribose availability was associated with greater representation without eliminating the community imbalance.

These observations distinguish individual growth from population-level success under spatial structure. Our findings indicate that in a densely occupied environment, individual growth need not translate into proportional increases in population representation. Yet the poor growth of the ribose specialist itself remained to be explained: why was it disadvantaged in the shared resource environment despite having access to a distinct carbon source?

### Metabolic specialization does not imply physiological independence

Metabolic specialization separates the resources organisms can utilize for growth, but it may not eliminate their physiological responses to other substrates present in the environment. To examine this possibility, we asked whether adding a sugar that did not support growth on its own influenced the growth of each specialist on its retained substrate.

In batch cultures, each specialist was grown on 0.05% of its usable sugar, either alone or with 0.05% of the other sugar. Adding the second sugar increased total sugar concentration while leaving the concentration of the substrate supporting growth unchanged. We used a detectable growth onset that was defined by an OD threshold rather than by a fitted mechanistic lag parameter.

The responses differed markedly between specialists (Fig. 4A; Fig. S4). Adding ribose to the xylose specialist delayed detectable growth onset and reduced biomass accumulation at 24 h relative to growth on xylose alone. Adding xylose to the ribose specialist had a substantially stronger effect, resulting in a pronounced delay in detectable growth and reduced biomass accumulation relative to growth on ribose alone. Thus, the additional sugar impaired growth in both cases, but the magnitude of this response differed between the two specialists.

**Figure 4.**
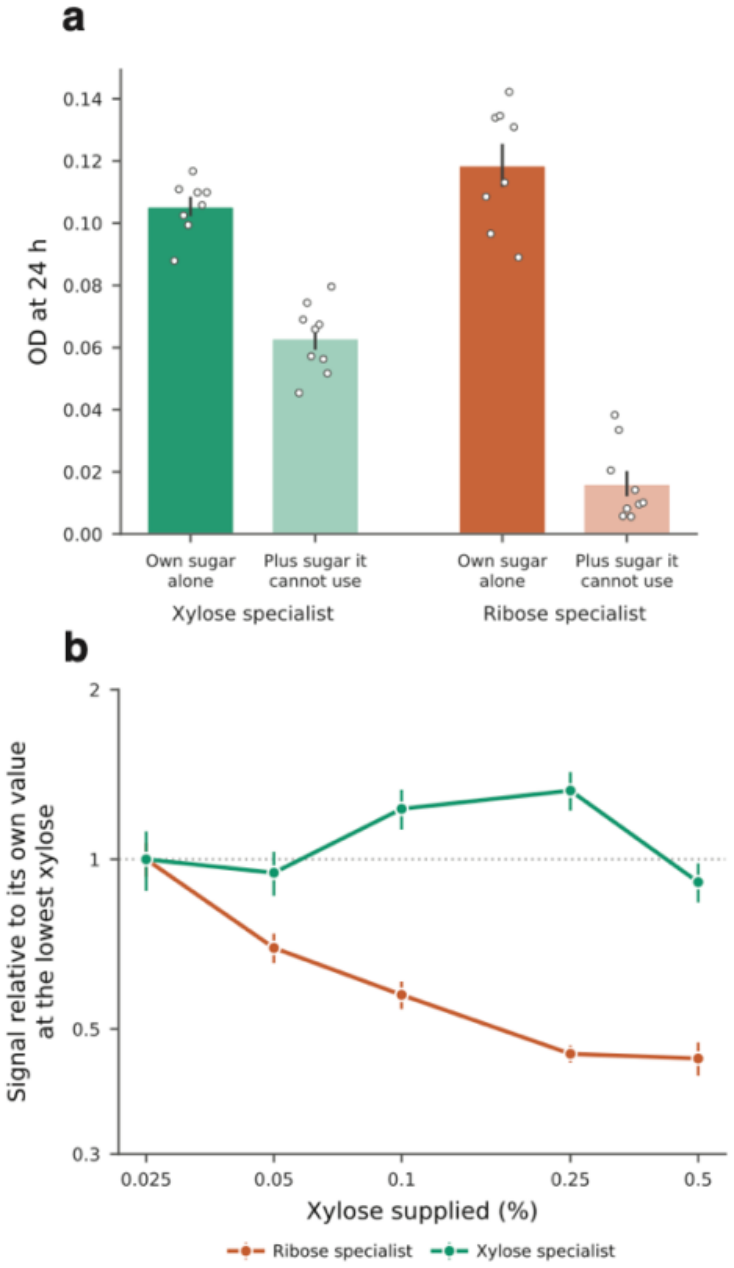
A non-utilizable carbon source produces an asymmetric physiological response. (A) OD at 24 h for each specialist grown on 0.05% of its usable sugar, either alone or with an additional 0.05% of the sugar it could not metabolize. Adding the non-utilizable sugar reduced the xylose specialist’s OD to 0.60 of its single-sugar value (P = 6 × 10^-4^) and the ribose specialist’s OD to 0.14 of its corresponding value (P = 8 × 10^-5^). Detectable growth onset increased from 4.4 to 7.2 h for the xylose specialist and from 5.4 to 30.2 h for the ribose specialist. Because the ribose specialist continued to grow at the end of the 48-h assay, the expected OD plateau was not observed, so a matched-time comparison was used. (B) Normalized strain-specific fluorescence across the mixed-resource concentration matrix, plotted relative to each channel’s value at the lowest xylose concentration. The ribose specialist’s fluorescence decreased by 0.257 log_2_ units per doubling of xylose (P = 2 × 10^-18^), reaching approximately 0.44 of its initial relative value across the concentration range. Ribose had no detectable linear effect on its signal (P = 0.55), and the xylose specialist’s signal showed no detectable linear trend with either substrate (P = 0.11 and 0.19). Results are based on 150 wells across two runs. The fluorescence measurements do not independently establish absolute population abundances.

Importantly, the ribose specialist had not reached its final biomass plateau in mixed medium by the end of the 48-h assay. The pronounced difference therefore reflects delayed growth and reduced biomass accumulation over the measured period; whether the attainable final biomass is also reduced could not be determined.

We next asked whether the same physiological asymmetry was reflected within the mixed community. Examining the two fluorescence channels separately revealed that increasing xylose reduced the ribose-specialist signal (Fig. 4B). No linear ribose trend was detected in that signal, and no linear trend with either sugar was detected in the xylose-specialist channel. These measurements do not distinguish changes in cell number from changes in fluorescence per cell, however, but they do identify a concentration-dependent reporter response alongside the direct monoculture growth response.

These findings demonstrate that metabolic complementarity does not necessarily confer physiological independence. Xylose does not support growth of the ribose specialist on its own, yet its presence substantially alters growth on ribose. This physiological response provides a plausible explanation for the growth disadvantage of the ribose specialist in mixed-resource environments and may contribute to the underperformance of the complementary specialist community.

The relationship between metabolic diversity and community function depends on how individual metabolic capabilities are expressed within communities. Resource complementarity has long been recognized as a mechanism through which biodiversity can enhance ecosystem functioning (5). However, experimental work has also demonstrated that niche differentiation need not increase community productivity (10, 23). Our findings identify a physiological constraint that can contribute to this disconnect. Although the two specialists collectively retained the carbon-utilization capabilities of their generalist parent, their combined performance fell below that of the generalist and below the additive expectation derived from growth on their respective substrates. Importantly, at the condition where this comparison was possible, the additional deficit associated with coculture was not detectable when the physiological effects of the mixed-resource environment were incorporated into the additive benchmark. Thus, community underperformance can arise partly from how individual organisms respond to the resource environment they share, rather than exclusively from interactions emerging when they grow together.

Metabolic specialization does not necessarily eliminate physiological responses to resources outside an organism’s metabolic repertoire. This distinction is particularly relevant to majority of heterotrophic bacteria, where metabolic activity is coordinated through interconnected regulatory networks. Previous work has shown that carbon-source preferences emerge through regulatory interactions among metabolic pathways and that these interactions can persist following the loss of catabolic functions (14, 24–26). In our system, the pronounced delay in growth of the ribose specialist in the presence of xylose is consistent with the persistence of such regulatory interactions. Although XylR-dependent repression of ribose metabolism provides a plausible explanation, the underlying molecular mechanism remains to be established. More broadly, our observations suggest that the evolutionary loss of metabolic functions, a process implicated in the emergence of microbial specialization and metabolic dependencies(8, 9), may not necessarily be accompanied by the loss of the associated regulatory responses. The metabolic repertoire of an organism may therefore capture only part of its physiological relationship with its environment.

This distinction has implications for how we characterize microbial ecological niches. Niche differentiation is generally understood to promote coexistence by reducing the extent to which organisms limit one another, provided that these benefits are sufficient to overcome differences in competitive ability (3, 4). Our findings illustrate how differences in resource utilization can coexist with substantial asymmetries in physiological responses to those same resources. In particular, increasing the availability of a resource need not exclusively benefit the population capable of utilizing it, because that resource may also influence the performance of other community members. Our work introduces an additional dimension to resource partitioning: organisms may occupy complementary metabolic niches while remaining physiologically coupled to their shared environment. Characterizing this coupling may help explain why community composition and functioning are not always predictable from the metabolic capabilities of their constituent populations.

The ecological consequences of physiological differences also depend on the timing and spatial organization of growth. Growth rate is only one component of microbial fitness; differences in growth onset and other growth traits can alter competitive outcomes and coexistence in resource-dependent ways (27, 28). Such differences may be especially consequential during the establishment of spatially structured communities. Previous studies have shown that founder composition, genetic drift, mechanical interactions, and competition for space can influence population organization independently of differences in growth rate (29, 30).

These considerations are particularly relevant in natural microbial habitats, where resource heterogeneity and spatial organization are closely intertwined. On marine particles, the timing of colonization and resource utilization can determine microbial succession and the collective degradation of organic matter (31, 32). In soils, the geometry of pore spaces and the spatial distribution of resources influence the organization and activity of bacterial populations (33). In host-associated environments, including the intestinal mucus layer, spatial organization and access to host-derived nutrients contribute to the establishment and maintenance of distinct microbial populations (34). Across these environments, organisms encounter resources that they may not themselves metabolize, while their ability to exploit favorable conditions depends on their physiological state, location, and the history of community establishment. Our results suggest that the ecological benefits of metabolic specialization are therefore context dependent. Although resource partitioning creates opportunities for complementary populations to persist, whether these opportunities are realized depends on physiological responses to the shared environment and the population processes through which those responses translate into ecological outcomes.

## Conclusion

Our findings highlight a limitation of characterizing microbial ecological niches solely through metabolic capabilities. Predicting how specialization shapes microbial diversity and ecosystem functioning requires understanding not only which resources organisms consume, but also how they respond to resources they do not consume and how these responses translate into population success in spatially structured environments.

## Materials and Methods

### Bacterial strains and experimental design

We used isogenic *E. coli* (MG1655-derived) strains carrying deletions in *rbsK* or *xylA*, which prevent utilization of ribose and xylose, respectively. The *rbsK* and *xylA* deletions were transferred from Keio collection strains JW3731-1 (CGSC 10724) and JW3537-1 (CGSC 10610), respectively, into the fluorescently labeled parental backgrounds by P1vir-mediated transduction (35, 36). Transfer of the *rbsK* deletion into TB204 generated the sfGFP-labeled xylose specialist, designated Δ*rbsK*-GFP, whereas transfer of the *xylA* deletion into TB205 generated the mCherry-labeled ribose specialist, designated Δ*xylA*-mCherry. Transductants were selected on agar containing 50 μg/mL kanamycin and screened for the corresponding fluorescence. The substrate-utilization defects were confirmed by testing growth in M9 minimal medium containing ribose or xylose as the sole carbon source. Δ*rbsK*-GFP did not grow on ribose, and Δ*xylA*-mCherry did not grow on xylose. A mixture of the two fluorescently labeled wild-type strains, WT-GFP (TB204-GFP) and WT-mCherry (TB205-mCherry), was used as a reference for generalist population dynamics(37).

### Batch growth measurements

All experiments were conducted in M9 minimal medium (47.76 mM Na_2_HPO_4_, 22.04 mM KH_2_PO_4_, 8.56 mM NaCl, 18.69 mM NH_4_Cl), supplemented with 1 mM MgSO_4_, 0.1 mM CaCl_2_, and the indicated carbon sources. Precultures were initiated from frozen stocks and grown overnight in M9 medium containing 0.1% glucose at 37 °C with shaking at 150 rpm. Cells were harvested by centrifugation at 8,000 *× g* for 5 min, washed twice with carbon-free M9 medium, and resuspended for inoculation. Growth (measured as optical density at 600 nm; OD_600_) was measured using time-resolved absorbance in black-walled, clear-bottom 96-well plates (Greiner Bio-One μClear^TM^ polystyrene microplates; catalog no. 07-000-088) using a Tecan Infinite 200 PRO plate reader. Plates were incubated at 37 °C, and measurements were recorded every 30 min following 15 min of orbital shaking. GFP fluorescence was measured at excitation and emission wavelengths of 500 and 539 nm, respectively, and mCherry fluorescence at 579 and 616 nm, respectively. A fixed manual detector gain of 80 was used for both fluorescence channels across all plates. Monoculture fluorescence readings provided the corresponding reference signal for each specialist. Single-label controls were used to assess signal detection in the alternate fluorescence channel. Fluorescence signals and their ratio were analyzed as relative reporter readouts and were not converted to cell concentrations or population fractions. Specialists and the generalist were assayed across concentrations of 0.025, 0.05, 0.1, 0.25, and 0.5% (w/v) of their corresponding usable sugars. The specialist coculture and generalist were additionally grown along an equal-ratio ribose–xylose series spanning 0.05–1.0% total sugar. A separate resource matrix varied ribose and xylose concentrations independently.

Maximum growth rate was estimated using the maximum slope of log-transformed, baseline-corrected absorbance over five-point sliding windows, retaining fits satisfying an R^2^ threshold of 0.98 and predefined minimum absorbance and growth thresholds. Maximum OD was defined as the highest baseline-corrected absorbance observed during the assay.

For the main analysis, a common inferred baseline of 0.0895 OD units was retained for consistency across the dataset. Independently measured medium-only controls gave a baseline of 0.0844; sensitivity analysis confirmed that the choice of baseline did not change the direction of the principal comparisons. Previously baseline-corrected data were not subjected to additional subtraction.

### Additivity comparisons

We evaluated community performance against two additive benchmarks. The first was calculated as the sum of the maximum OD values of the specialists grown separately on their respective usable sugars at the concentrations supplied in the coculture. The second used maximum OD values from specialists grown separately in the same mixed-sugar environment experienced by the coculture. The latter comparison was available at the matched mixed-medium condition. These benchmarks were used to distinguish the performance expected from independent utilization of the respective substrates from the physiological consequences of exposure to the mixed-resource environment.

### Sugar-interference assays

Each specialist was grown on 0.05% of its usable sugar, either alone or with an additional 0.05% of the sugar it could not metabolize. Detectable growth onset was defined as the first time point at which absorbance exceeded the mean of the first three readings by 0.02 OD units.

Because the ribose-specialist cultures exposed to mixed sugars were still increasing in OD at the end of the experiment, comparisons of accumulated biomass were conducted at a matched observation time of 24 h rather than using a censored maximum OD.

### Microfluidic imaging and single-cell analysis

Spatial growth was examined in microfluidic growth devices with chambers that confined cells to a monolayer(32, 37, 38). Chambers were 0.75 µm high, with lateral dimensions of 60 × 60 µm or 60 × 90 µm and opened onto feeding channels measuring 22 µm in height and 100 µm in width. Microfluidic chips were fabricated by replica molding polydimethylsiloxane (PDMS; Sylgard 184, Dow Corning) at a 1:10 (curing agent: base) ratio onto a master mold. The PDMS was cured overnight at 80 °C and cut into individual chips. Inlet and outlet ports were formed using a 0.78-mm punch. The PDMS chips and glass coverslips were plasma-treated for 1 min and brought into contact to bond the devices. Washed cultures were then loaded through the outlet port using a micropipette. Specialist communities were grown in shallow microfluidic chambers under equal ribose and xylose supply at different total concentrations, as well as under a condition with excess ribose at matched xylose supply. Differentially labeled generalist populations were examined under matched mixed-resource conditions. Fresh M9 minimal medium containing the indicated carbon sources was supplied continuously using a syringe pump (NE-300, New Era Pump Systems) fitted with a 50-mL syringe. The fluid-delivery assembly used microbore tubing (inner diameter, 0.76 mm; outer diameter, 2.29 mm; Saint-Gobain Tygon^TM^) and polytetrafluoroethylene tubing (inner diameter, 0.3 mm; outer diameter, 0.8 mm; Adtech) connected to the chip inlet. Medium was delivered at 0.5 mL h^-1^, and chambers were allowed to become fully colonized before time-lapse imaging began.

Time-lapse imaging was performed using a fully automated Nikon Ti2-E inverted microscope equipped with a 100× oil-immersion objective in a temperature-controlled enclosure maintained at 37 °C. Phase-contrast, sfGFP, and mCherry images were acquired every 5 min, with exposure times of 100 ms for phase contrast and 50 ms for each fluorescence channel. Acquired images were analyzed using midap (39) [v0.3 or higher; https://github.com/Microbial-Systems-Ecology/midap_public] for cell segmentation and tracking. Cross-condition comparisons used the first 40 common segmented frames for each chamber, corresponding to a matched observation window of approximately 3.25 h.

Relative population representation was calculated as the area segmented by each specialist divided by the combined area occupied by both populations. Individual growth rates were estimated from exponential fits to cell-length trajectories, retaining non-negative rates with an R^2^ of at least 0.8. Chamber-level comparisons were based on the medians of individual tracked-cell growth rates.

Spatial assortment was quantified as the abundance-corrected excess of same-type neighbors within a 60-pixel radius over that expected from the composition of each chamber. The index was used to assess spatial organization independently of changes in relative abundance.

### Statistical analysis

Concentration responses were analyzed using linear models with log_2_-transformed substrate concentration and experimental run as a covariate. Specialist–generalist strain comparisons included genotype and genotype-by-concentration terms. Maximum OD responses were additionally described using saturating concentration-response models. Differences between experimental conditions were evaluated using Mann–Whitney or Wilcoxon signed-rank tests as appropriate, and rank associations using Spearman correlations. Chambers were treated as the experimental units for microfluidic comparisons. All numerical estimates, confidence intervals, sample sizes, and statistical test results are reported in the figure legends.

## Data Availability

The data and code supporting the findings of this study will be made publicly available through Zenodo upon publication of this article. The repository DOI will be provided upon publication.

## Declaration of AI

Claude was used to assist with the development and refinement of code for growth and image analysis, and ChatGPT was used for routine language editing and refinement of the manuscript. All AI-assisted outputs were reviewed and validated by the authors, who take full responsibility for the scientific content, analyses, interpretation, and conclusions presented in this study.

## Author Contributions

S.T. and G.D. conceived and designed the research. S.T., S.B. and L.P. performed the batch growth experiments and microfluidic assays. S.T. and G.D. analyzed the growth kinetics, single-cell imaging, and spatial organization data. S.T. and G.D. interpreted the results and wrote the manuscript. All authors contributed to manuscript revision and approved the final version.

## Acknowledgments

We thank all members of the Microbial Ecosystems Lab for their insightful discussions, constructive feedback, and support throughout this study. This research was supported by the National Institute of General Medical Sciences of the National Institutes of Health through a Maximizing Investigators’ Research Award (1R35GM165547-01) and by the Biodesign Institute and the School of Molecular Sciences at Arizona State University.

