## Supplementary Information for "Carbon-source specialization does not confer physiological independence in microbial communities"

*Corresponding author: glen.dsouza@asu.edu*


### Supplemental Figures

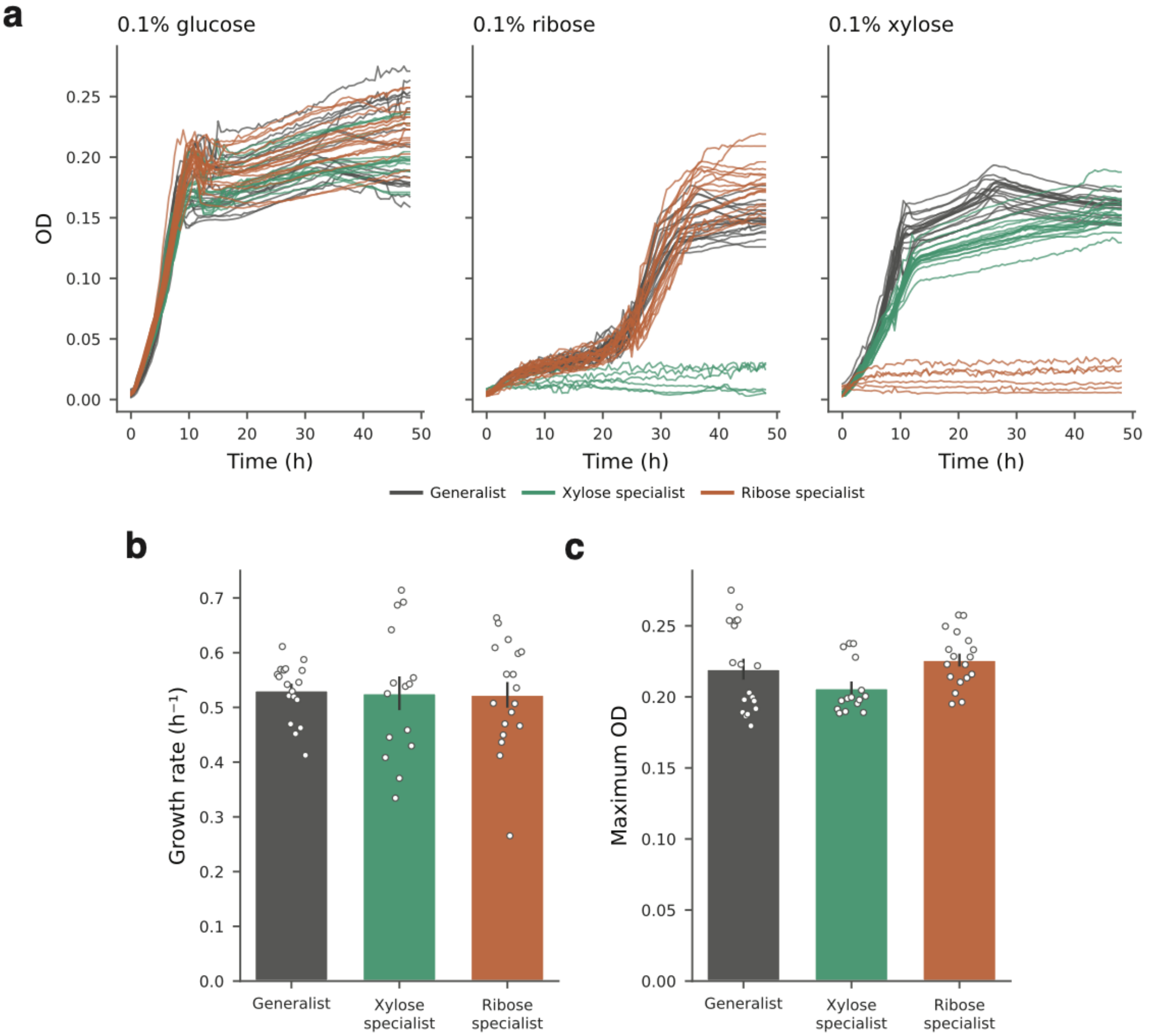


**Figure S1. Growth physiology of specialists and generalist on individual substrates.** (A) Blank-corrected absorbance trajectories for all three strains on glucose, ribose, and xylose at 0.1% substrate. The specialists grow on glucose and their respective usable sugars, but not on the substrates blocked by their deletions. (B, C) Maximum growth rate and maximum OD on 0.1% glucose for the generalist and both specialists, showing no detectable differences in growth rate (specialist/generalist ratios of 0.99 and 0.98; $P = 0.58$ and 0.91) or maximum OD (ratios of 0.94 and 1.03; $P = 0.39$ and 0.38).

Means ± SEM, with individual wells overlaid (xylose specialist 15 wells, ribose specialist 18, generalist 18); Mann–Whitney tests.

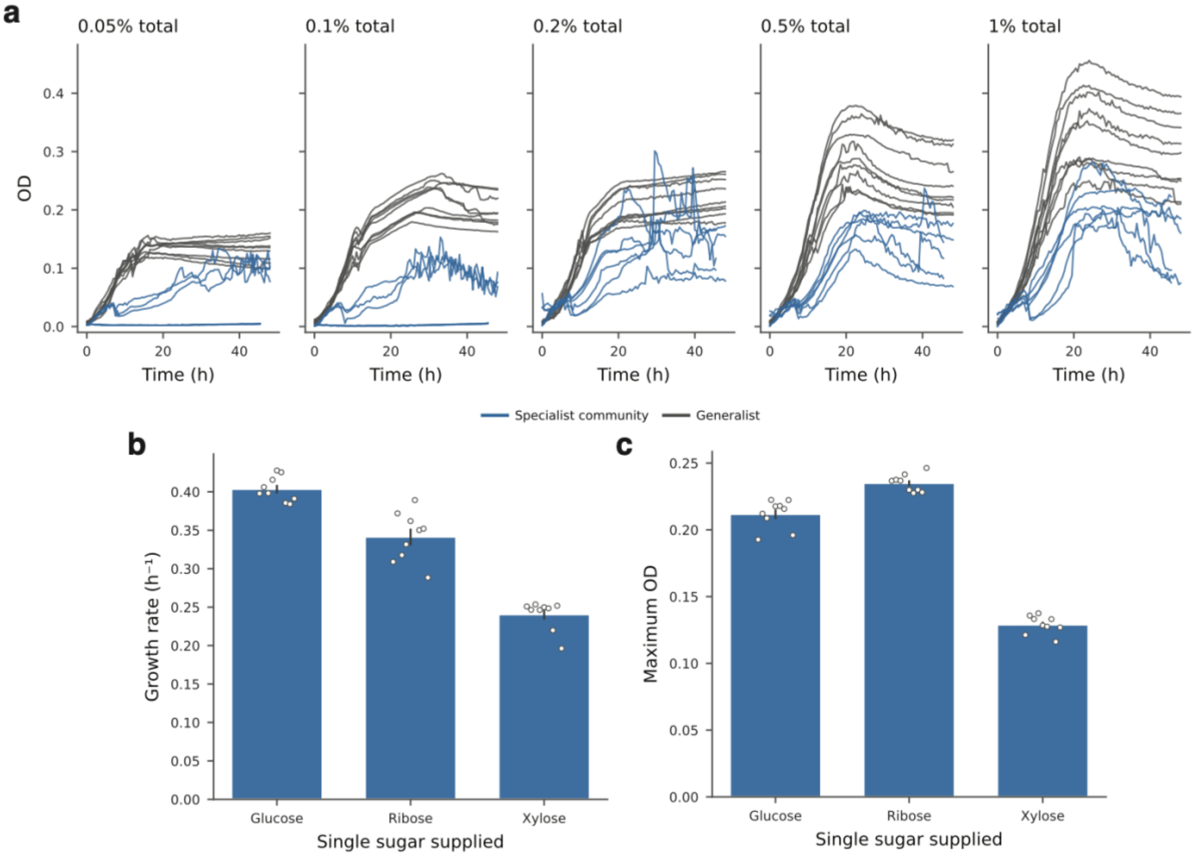


**Figure S2. Growth of the specialist community under single- and mixed-resource conditions.** (A) Blank-corrected growth trajectories of the specialist coculture and generalist across the equal-ratio mixed-sugar concentration series. (B, C) Maximum growth rate and maximum OD of the specialist community on glucose, ribose, or xylose alone. Under single-sugar conditions, only the corresponding specialist can grow on the supplied sugar. Both specialists can grow on glucose. Data are plotted as means ± SEM with individual wells overlaid.

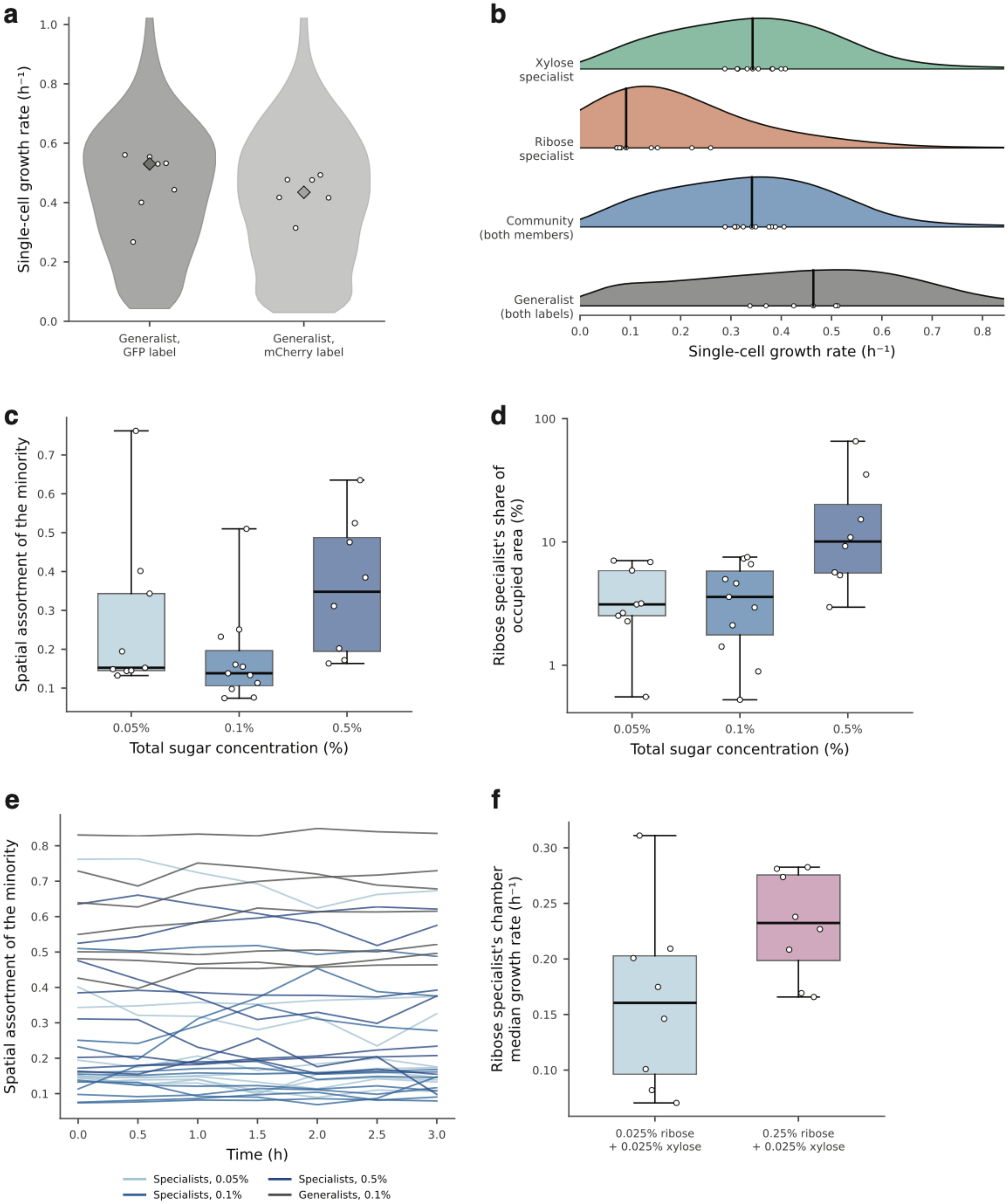


**Figure S3. Resource-dependent single-cell growth and spatial population dynamics under confinement.** (A) Growth-rate distributions of the two differently labeled generalist populations, used to assess label-associated growth differences. (B) Growth-rate distributions of the two specialists, the pooled specialist community, and the generalist at 0.1% total sugar. The pooled specialist-community rate was 0.342 $h^{-1}$ compared with 0.464 $h^{-1}$ for the generalist ($P = 0.008$; 11 and 7 chambers). The pooled specialist-community distribution was strongly weighted toward the dominant xylose specialist (97.6% of cells), rather than representing equal contributions from both members. (C) Abundance-corrected spatial assortment across total-sugar concentrations; no detectable concentration response was observed ($P = 0.17$). (D) Standing ribose-specialist occupied-area fraction across the same concentration series (medians 3.1%, 3.6%, and 10.1% at 0.05%, 0.1%, and 0.5% total sugar), an increase of 4.9 percentage points per doubling of supply ($P = 0.007$). In C and D, n = 9, 11, and 8 chambers; box plots show medians, quartiles, and full ranges. (E) Spatial assortment over the matched observation interval; assortment did not show detectable temporal changes across the chamber conditions (all $P > 0.29$). The overall assortment index was 0.259 for specialist communities compared with 0.594 for neutral generalist controls ($P = 5 \times 10^{-5}$). (F) Ribose-specialist chamber-median growth rates at matched xylose supply (0.025%) with standard (0.025%) or enriched (0.25%) ribose; medians were 0.162 and 0.231 $h^{-1}$ ($P = 0.08$). (G) Comparison of batch and chamber growth-rate estimates at matched usable-sugar concentrations; chamber-to-batch ratios ranged from 0.68 to 1.36 across eight comparisons, without a statistically detectable rank correlation (Spearman's $\rho = 0.53$, $P = 0.18$). (H) Predicted versus observed changes in ribose-specialist logit share under the differential exponential-growth model. The predicted decline was approximately 0.51 compared with an observed decline of approximately 0.12 in the paired-chamber subset ($P = 4 \times 10^{-4}$; $n = 29$); predicted and observed changes were not correlated ($\rho = -0.06$, $P = 0.74$).

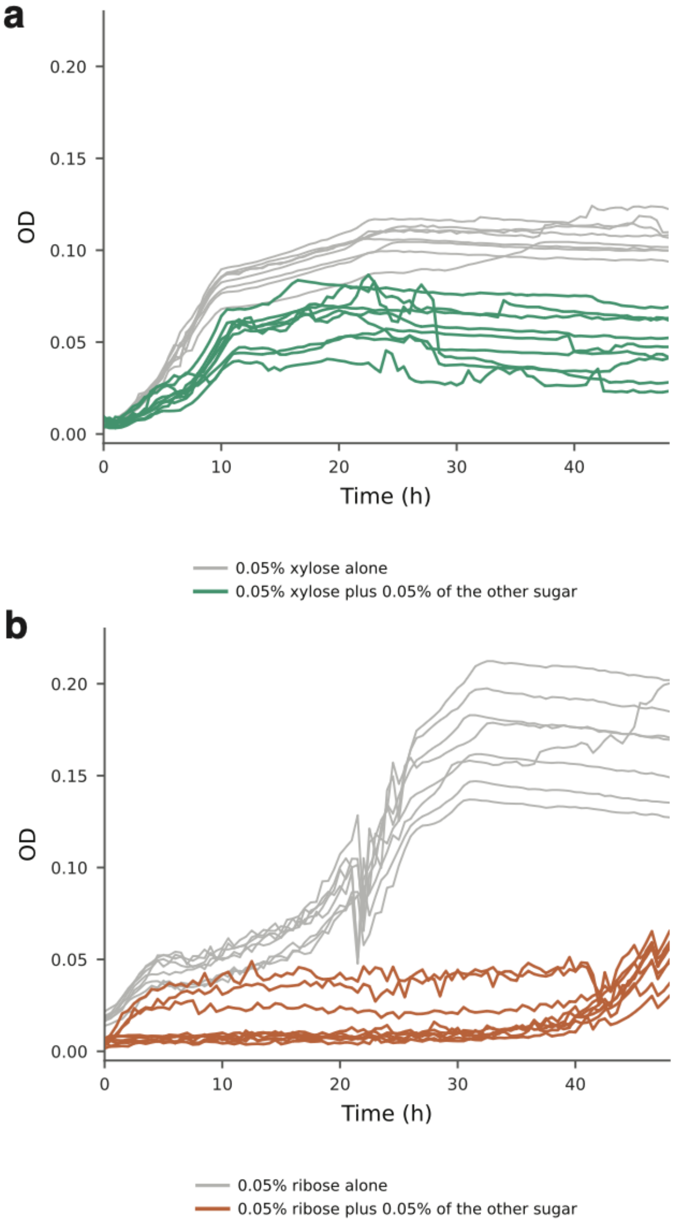


**Figure S4. Growth trajectories underlying the sugar-interference experiments.** Absorbance trajectories of (A) the xylose specialist and (B) the ribose specialist grown on 0.05% of the usable sugar, either alone (grey) or in the presence of 0.05% of the nonutilizable sugar (color); nine wells per condition. In six of nine mixed-sugar wells, the ribose specialist remained near baseline until approximately 41–46 h, and none had reached a final plateau by the end of the 48-h experiment, motivating the matched-time comparison used in Figure 4A.
